# Perinatal high-fat diet results in delayed attainment of developmental milestones and altered circulating inflammatory cytokines in neonatal rat offspring

**DOI:** 10.64898/2026.12.07.772133

**Authors:** Lindsey K. Macias, Lindsay D. Strehle, Zachary A. Cordner, Shannon O’Brien, Andrew S. Aston, Lauren Jantzie, Timothy H. Moran, Kellie L. Tamashiro

## Abstract

**Introduction:** Delayed attainment of developmental milestones is often indicative of impaired neurodevelopment and intellectual disability. Previous data from our lab and others have shown that maternal high-fat (HF) diet results in cognitive impairment and altered hippocampal gene expression in adult rat offspring. Here we determined whether deficits in early neurodevelopment may be a prelude to cognitive deficits later in adulthood.

**Methods:** Two cohorts of timed-pregnant Sprague Dawley rats were fed either standard laboratory chow (CH) diet (13% kcal fat) or a purified HF diet (60% kcal fat) during gestation and lactation (n=6/diet group). On postnatal day (P)1, litters were culled to 10 pups per litter (5 male, 5 female). From P2 to P16, male and female pups were then tested using a battery of 12 neurodevelopmental tests to assess maturation of the nervous system.

**Results:** Achievement of the negative geotaxis task was significantly delayed in both male (CH: day 8.0±0.3 vs. HF: 9.1±0.4, P<0.05) and female (CH: day 8.4±0.1 vs. HF: 9.0±0.2, P<0.05) HF offspring. Cliff avoidance was delayed only in female HF offspring (CH: day 4.9±0.3 vs. HF: 6.1±0.3, P<0.05) and surface righting time was delayed only in male HF offspring (CH: 5.8±1.2 vs. HF: 11.4±3.2 sec, P<0.05). Inflammatory cytokines IL-4, IL-10, IFN-gamma were significantly increased in plasma from P14 HF male offspring, but not females.

**Conclusion:** These data suggest that early risk factors like exposure to maternal high fat diet may significantly impair offspring neurodevelopment by altering neurodevelopment and systemic inflammatory status during the postnatal period in a sex-specific manner.

## Introduction

Neurodevelopmental disorders (NDDs) including conditions like autism spectrum disorder (ASD), attention-deficit/hyperactivity disorder (ADHD), intellectual disability, and learning disorders, affect approximately 15% of the global population [1]. Delayed developmental milestones are one of the earliest clinical indicators for neurodevelopmental disorders, often suggestive of atypical brain development, which may impact an individual’s ability to reach physical, cognitive, or social skills at the expected age. While several genes have been identified to increase genetic predisposition to NDDs, there are often environmental exposures or stressors that contribute to whether a disorder fully manifests, particularly if the exposure occurs a critical developmental stage [2, 3].

Globally, the combined prevalence of maternal overweight and obesity during pregnancy is estimated to be around 44% [4]. Faced with an expanding global burden of obesity, understanding the effects of maternal HF diet consumption on offspring neurodevelopment is of increasingly critical importance. Epidemiological studies and animal models provide evidence that maternal diet and metabolic condition are important in programming the neural circuitry that regulates offspring behavior, often resulting in a persistent impact into adulthood. Previous data from our lab and others has shown that maternal HF diet results in cognitive impairment, altered hippocampal gene expression, and deficits in reward behavior in adult rat offspring [5, 6]. Here, we investigated whether maternal high fat diet (mHFD) is associated with deficits in early neurodevelopment that precede the cognitive deficits seen later in adulthood. We hypothesized that mHFD consumption during the perinatal period delays attainment of developmental milestones in rat offspring indicative of impaired neonatal neurodevelopment.

To address this, we used a battery of neurodevelopmental reflex tests to assess maturation of the nervous system in rodents [7, 8]. Analogous reflex tests have also been developed for human newborns and infants [9]. Of note, these neurological reflexes are involuntary and automatic in that these behaviors do not require learning and memory. Abnormal or delayed attainment of developmental milestones is predictive of increased risk for NDDs in offspring [9]. This can present as delayed acquisition, delayed cessation, prolonged presence, or reappearance later in life. We then assessed for levels of inflammatory cytokines that are thought to impact neurodevelopment.

While there is a vast literature studying the impact of maternal immune activation on offspring attainment of neurodevelopmental milestones [10–15], there are few studies that assess developmental milestones in the context of mHFD. Obesity is often characterized by increased levels of chronic low-grade inflammation [16, 17]. Although levels of inflammation in diet induced obesity models using high fat diet are less severe than models of acute infection, exposure to chronic low-grade inflammation during critical developmental windows may alter the neurodevelopmental trajectory of offspring.

Based on our previous findings, which demonstrate that mHFD during gestation and lactation results in altered placental morphology [18], gut microbiota composition [19], hippocampal gene expression and cognitive impairment in adult rat offspring [5], we hypothesized that HF-diet exposure during the perinatal period alters neurodevelopmental trajectory. Our results indicate that mHFD exposure delayed several developmental milestones, which may be linked to increased levels of systemic inflammation also present during the neonatal period.

## Methods

### Animals

Timed-pregnant Sprague Dawley rats (Charles River, Raleigh, NC) were randomized into two diet groups (n = 6 dams per group) at gestation day (G)2 and provided with ad libitum access to either standard chow (“CHOW”, Harlan Teklad 2018, 13% fat) or a purified high fat diet (“HF”, Research Diets D12492, 60% fat) throughout gestation and lactation. On postnatal day (P)1, litters were culled to 10 pups per litter (5 male, 5 female). Three pups per litter per sex were used for each behavioral test described below, and then scores were averaged for each litter and sex. The data here were collected over 2 cohorts of animals, each cohort with a sample size of n=6 litters per each diet group. Behavioral testing and plasma cytokines were measured in separate cohorts to control for any effects of maternal separation during reflex testing on inflammatory state during development. Only one male and one female offspring from each litter were sacrificed for plasma collection at each timepoint (P14 and P21). Blood samples were collected via rapid decapitation in EDTA tubes and centrifuged at 3000 g at 4° C for 15 min for plasma cytokine and leptin analysis. A timeline of study activities is provided in Figure 1A. All animal procedures were approved by the Animal Care and Use Committee of the Johns Hopkins University School of Medicine.

**Figure 1.**
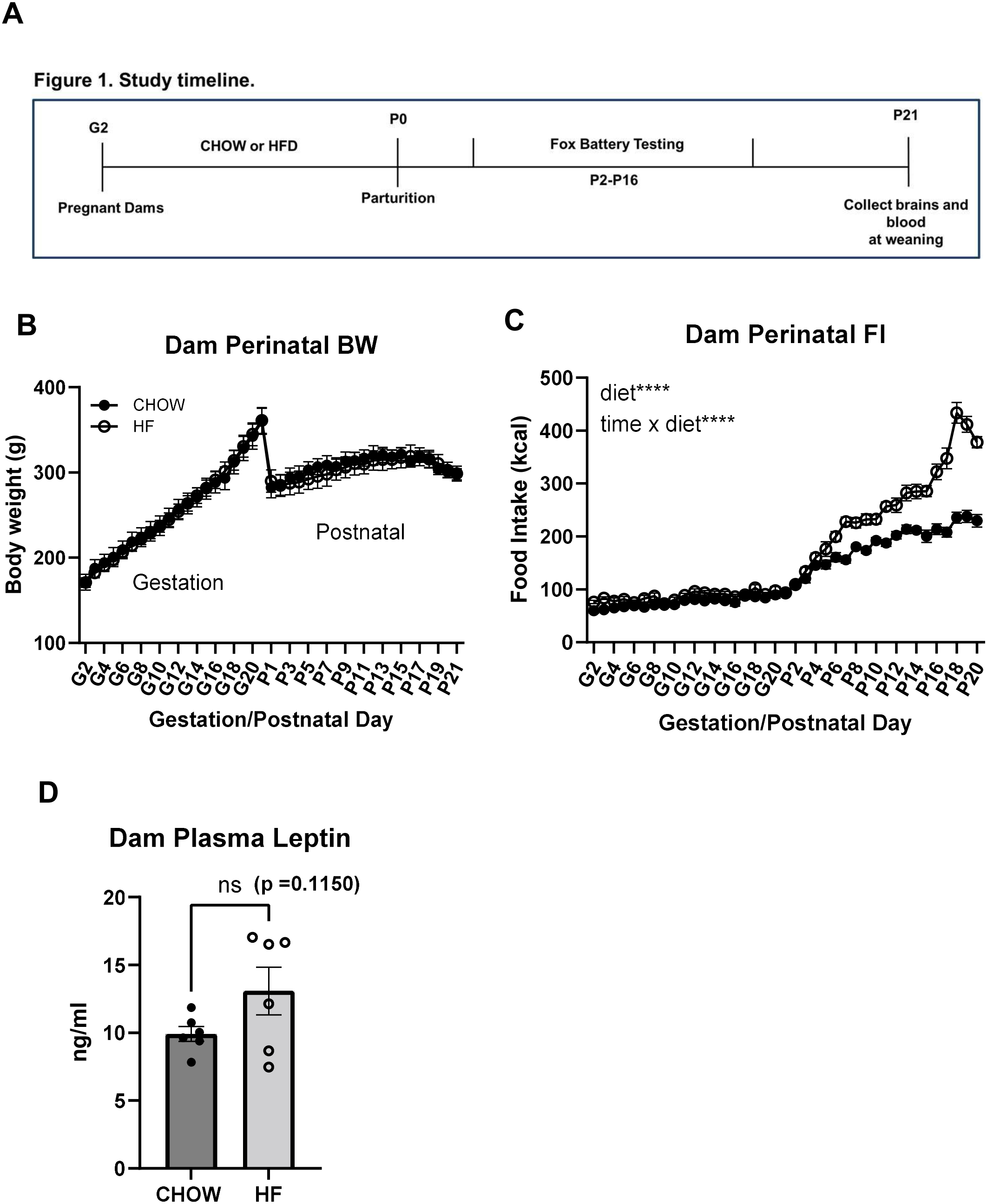
Food intake is increased in HF dams during gestation and lactation, but not body weight. (A) Diagram of study timeline. Maternal (B) body weight and (C) food intake during gestation and lactation. (D) Maternal plasma C-reactive protein (CRP) on gestation day 16-17 (E) Maternal plasma leptin on postnatal day 21.

### Plasma Leptin

Plasma samples were isolated from blood collected from pups on P21 immediately following rapid decapitation, EDTA treatment, and centrifugation. Samples were analyzed using an enzyme-linked immunosorbent assay (ELISA) for rat leptin (Sigma-Aldrich EZRL-83K) in accordance with manufacturer recommendations. ELISA plates were read on SpectraMax i3x using SoftMax Pro GXP microplate analysis software (Molecular Devices). All samples were run in duplicate with average intra- and inter-assay coefficients of variations (CVs) ≤ 10%.

### Fox Battery

Neonatal reflexes appear at different stages of development, and reflex testing has been developed both in humans and in rodents to assess maturation of the nervous system [20]. Male and female pups were tested using a battery of eight neurodevelopmental reflex tests (frequently referred to as the “Fox Battery”, described in Table 1) from P2 to P16 to assess maturation of the nervous system throughout neurodevelopment [7, 21]. Delay in attainment of such milestones are predictive of increased risk for neurodevelopmental disorders. The first day to achieve each milestone and time to successfully complete each behavior was recorded. The score of each reflex was recorded until criteria were met for two consecutive days. The day of the first occurrence of a positive reflex was used for further analyses. Testing for each reflex was terminated following two sequential days of a positive reflex.

**Table 1.** Fox Battery Timeline and description of behaviors tested in neonatal rat pups outlining criteria for successful completion or attainment. Postnatal day represents when the reflex is expected to be present. Behaviors were tested 1-2 days before expected onset.

| **Postnatal Day** | **Behavior** | **Description** |
|---|---|---|
| P3-7 | Surface righting | First day and time in seconds pups placed on their backs in a supine position return to the prone position with all four paws on the ground. |
| P3-9 | Forelimb grasping | First day pups remain suspended for at least 1 sec after grasping a thin rod with their forepaws. |
| P4-9 | Cliff avoidance | First day and time in seconds for pups positioned with forepaws and snout over the edge of a shelf turn and begin to crawl away from the edge. |
| P6-10 | Ear twitch | First day that the ear twitches after stimulation with the tip of a cotton swab. |
| P7-11 | Negative geotaxis | First day and time in seconds pups, placed head down on a 45-degree incline, to turn 180 degrees and begin to crawl up the slope. |
| P10-14 | Auditory startle | First day that pups respond with a quick involuntary jump after a small metal object is dropped on a lab bench 25 cm from the pup. |
| P12-15 | Eye opening | First day that both eyes are open. |
| P14-17 | Air righting | First day that pups, released upside-down from a height of approximately 60 cm, turn right-side-up and land on all four paws on a bed of shavings. |

On the day of testing, rat pups were removed from the dam and moved into the testing room 1 hour prior to reflex testing to allow for acclimation to the environment. During testing, pups were kept under a heating lamp (≤ 37°C) to maintain a stable body temperature.

### Surface righting

The surface righting reflex test, which tests for motor function and coordination, was conducted daily beginning on postnatal day (P)3 until successful completion of the task. Pups were held in a supine position lying face upward with all paws upright. Timer was started immediately after releasing the pup. Righting was achieved when a pup was able to roll or flip over onto all four paws with each paw perpendicular to the body. Pups were given a maximum of 15 seconds to achieve this goal. Scoring for surface righting was as follows: 0 points for lying on the back for greater than 15 seconds, 1 point for lying on the side, or 2 points for successful righting.

### Forelimb grasp

The forelimb grasp reflex test was conducted beginning on P3. An unwound paper clip was used as a rod for testing. The blunt rod was placed against the palm of the forepaw with light pressure applied to ensure that contact was made and pups could sense the rod. Scoring for the forelimb grasp was designated as 0 points for no grasping, 1 point for either left or right forepaw, or 2 points for successful grasping by both forepaws.

### Cliff avoidance

Cliff avoidance testing was conducted beginning on P4. Each rat pup was placed at the edge of a flat surface (a plastic cage divider) with forepaws and snout over the edge. Successful completion was demonstrated by the rat pup turning away from the edge of the cliff, a protective response. If the pup fell off the cliff, the experimenter’s hand was immediately placed beneath the pup to prevent impact. As a precautionary measure, a soft-landing pad made using a stack of folded bench pads was also placed under the cliff. Scoring for cliff avoidance was 0 for no movement or falling off the cliff, 1 point for attempting to move away from the cliff, but with limbs hanging off the cliff, and 2 points for successful movement away from the cliff.

### Hindlimb placing

Hindlimb placing tests were conducted beginning on P4. While holding or suspending the pup, the (smooth) edge of a flat surface (plastic ruler) was brushed gently to make contact with the dorsal surface of the pup’s foot. A positive hindlimb placing reflex was demonstrated by the pup raising its foot and placing the foot on to the flat surface of the object.

### Incisor Eruption

Starting on P5, emergence of the upper and lower teeth was assessed daily using a dissection microscope until successful attainment.

### Negative geotaxis

Negative geotaxis, which tests for vestibular and proprioceptive reflexes, was conducted beginning on P7 by placing a rat pup facing down a 45° angle slope and measuring the length of time to turn around and crawl up the slope. Latency to complete the 180° turn was measured, and a cut-off time of 60 seconds was considered a successful trial. If a pup failed to turn within 60 seconds, the maximum time was recorded and they were tested again the following day until reaching two sequential days of successful trials.

### Auditory startle

Auditory startle reflex was measured beginning on P10 until successful attainment. A loud bell sound was used to induce an immediate startle response, displayed by sudden extension of the head and limbs followed immediately by a crouching position or escape-avoidance behavior. Scoring for this reflex was binary (pass/fail).

### Eye opening

Eye opening was assessed in pups daily beginning on P12 until both eyes were opened. Scoring was designated as: 0 points for no visible eyes, 1 point for one visible eye, or 2 for both eyes open.

### Air righting

Air righting was assessed in pups daily beginning on P14 until successful attainment of the reflex. Pups were held in a supine position 30 centimeters above a soft landing pad and dropped in order to assess whether the pup was able to turn itself over mid-air and land on all four paws. Scoring was indicated as: 0 point for landing on the back, 1 point for landing on the side of the body, and 2 points for landing on paws.

### Rat V-Plex MSD

Inflammatory cytokines: interferon-gamma (IFN-γ), interleukin (IL)-10, IL-13, IL-1β, IL-4, IL-5, IL-6, C-X-C motif chemokine ligand (CXCL1), and tumor necrosis factor α (TNF-α) were measured in rat plasma collected at P14 using the MSD V-Plex Proinflammatory Panel 2 Rat kits (Mesoscale Discovery, Gaithersburg, MD, USA, cat. K15059D). The assay was performed according to manufacturer specifications. Plasma samples (1:2 dilution) were loaded in duplicate with prepared standards onto blocked and washed 96-well plates. Plates were read on a Quickplex SQ 120 Imager (MesoScale Discovery, Gaithersburg, MD, USA). If coefficient of variation was greater than 15%, the sample was not included in the analysis.

### Statistical analyses

Statistical analyses were performed using GraphPad Prism version 11.2.0 for Windows (GraphPad Software, Boston, MA, USA). Behavioral scores were averaged across 3 pups per litter, with each litter representing n=1. Group differences for behavioral tests were evaluated using unpaired two-tailed t tests corrected for multiple comparisons using the Holm-Šídák method. Group differences for inflammatory cytokines were evaluated using two-way ANOVA followed by Fisher’s post-hoc test. All data are presented in plots including individual data points and bars depicting the standard error of the mean (SEM). Significance was defined as *P*< 0.05.

## Results

Body weight of pregnant dams did not differ between diet groups during gestation and lactation (Fig. 1b; p > 0.05), although food intake was significantly increased in the HF dams (Fig. 1c; Diet: p < 0.0001, Time x Diet: p <0.0001). Plasma collected from HF dams after weaning on P21 had slightly elevated levels of leptin compared to levels in CHOW dams, although not to a statistically significant degree (p=0.1).

In offspring, body weight was significantly greater in HF pups than CHOW pups by P14 in both males and females (Fig. 2a,b); this persisted at P21 (p < 0.05) in both cases. Plasma leptin was significantly increased in HF male and female pups on P21 compared to CHOW controls (Fig. 2c,d; p < 0.001) suggesting increased adiposity in HF offspring by P21.

**Figure 2.**
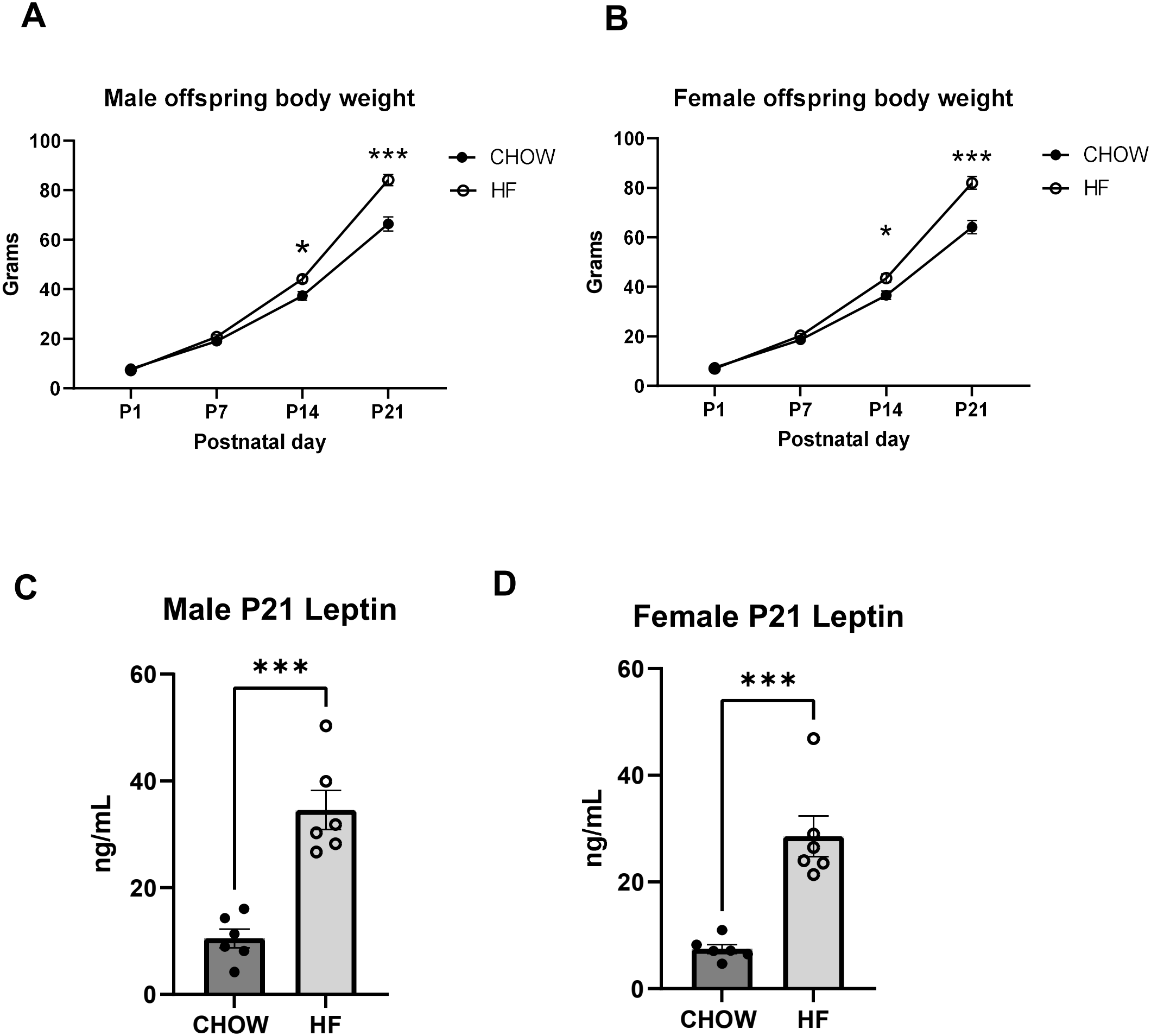
Offspring Body Weight and Plasma Leptin. (A) Both male and female HF offspring weighed significantly more by P14. (B) and on P21 (C), both male and female HF offspring had significantly higher plasma leptin levels compared to CHOW (*p < 0.05 vs. HF male; ***p< 0.001 vs. HF).

The first postnatal day of positive reflex scores for the following Fox Battery tests: forelimb/hindlimb grasp, surface righting, hindlimb placing, incisor eruption, auditory startle, eye opening, and air righting, did not differ between maternal diet groups for male or female offspring (Fig. 3a,b). Female HF pups took longer to attain cliff avoidance compared to CHOW controls (Fig. 3b; p<0.05), while there was no significant difference in first postnatal day in HF males (Fig. 3a). However, both HF male and female pups took longer to successfully attain negative geotaxis compared to CHOW controls (Fig. 3a,b; p<0.05).

**Figure 3.**
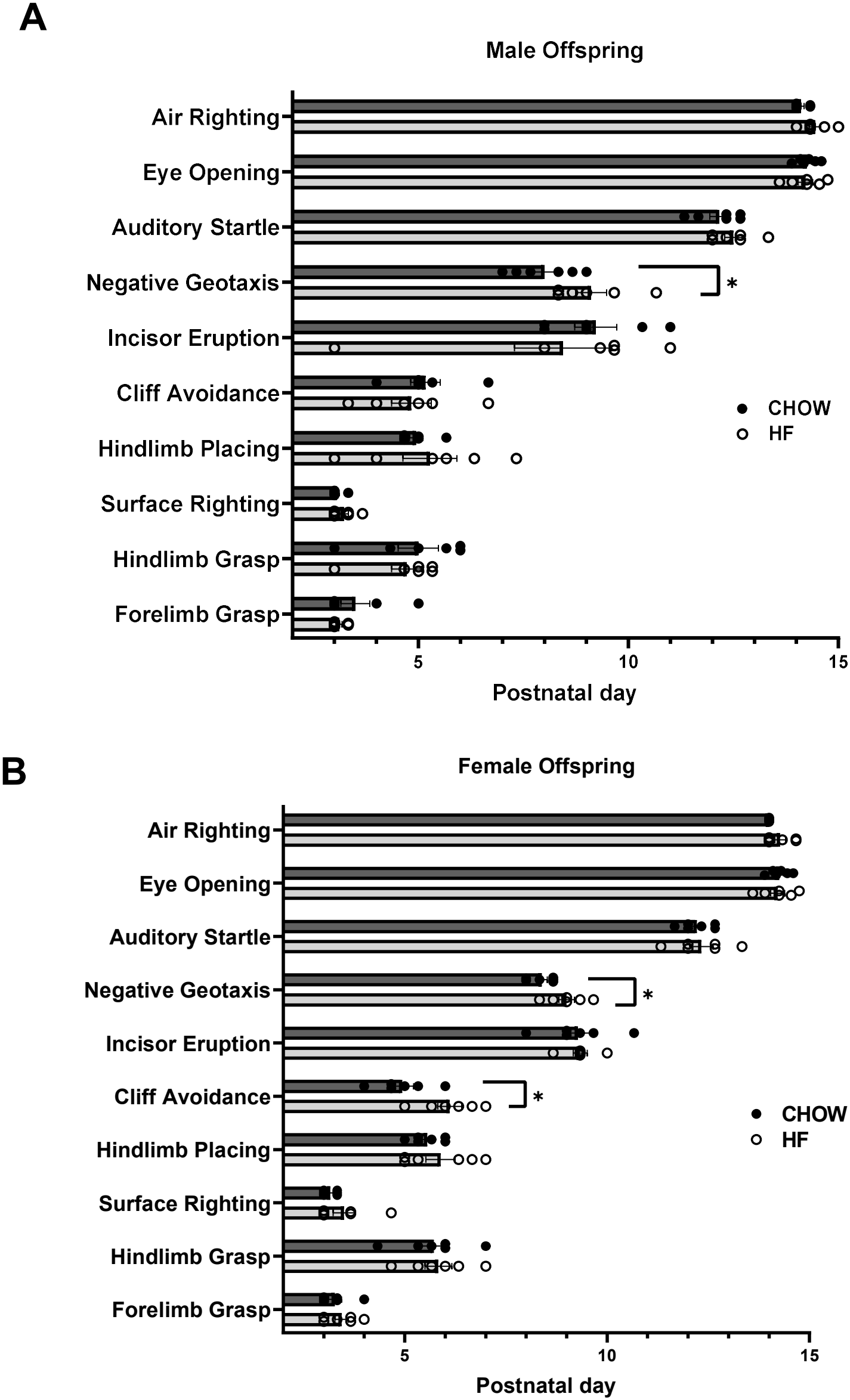
Timeline for Fox Battery reflex testing. First day of positive reflex for Fox Battery Behaviors in male (A) and female (B) neonatal offspring of CHOW and HF dams (n=6/diet group). (*p < 0.05)

While there were no differences in the first day of successful attainment for the surface righting task (Fig. 4b), there was a significant difference in the righting time, particularly in male offspring (Fig. 4c; main effect of diet p < 0.05), with the HF offspring taking almost twice as long compared to the CHOW offspring. This delay in surface righting may be attributed to altered motor development, although righting times were similar between diet groups by P5.

**Figure 4.**
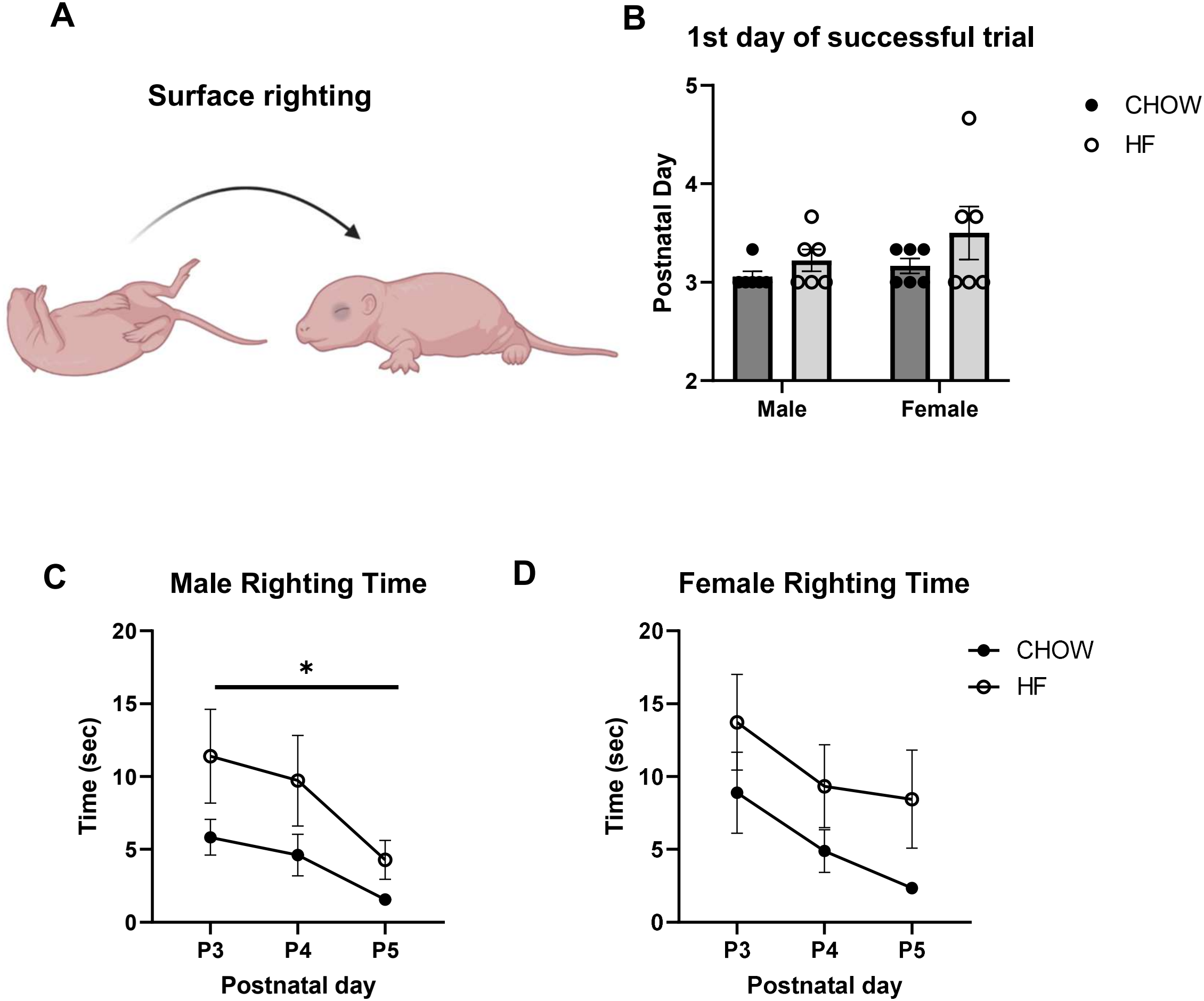
Surface Righting. (A) Surface Righting example (Created in BioRender. Macias, L. (2026) https://BioRender.com/3ta3yy0). (B) The first day to successfully complete the behavior was not significantly different between diet groups. (C) Male HF offspring took significantly longer to perform the behavior compared to controls. There was no significant effect of diet on righting time in females. (*p < 0.05)

The most prominent behavioral differences between maternal diet groups were seen in the negative geotaxis behavior (Fig. 5). Negative geotaxis is an innate sensorimotor reflex, in which a pup is placed facing downwards on an inclined plane and instinctively reorients itself to face uphill. Poor performance on the negative geotaxis tasks is often observed in rodent models of neurodevelopment and psychiatric disorders [22]. HF male and female offspring were delayed by about a day (p<0.05) until reaching their first successful trial (Fig. 5b). Additionally, the time to turn 180° up the slope was slower (p<0.05) in HF males and females from P7-9 (Fig. 5c,d). Increased latency to turn reversal has also been reported in offspring from maternal stress and deprivation models [22].

**Figure 5.**
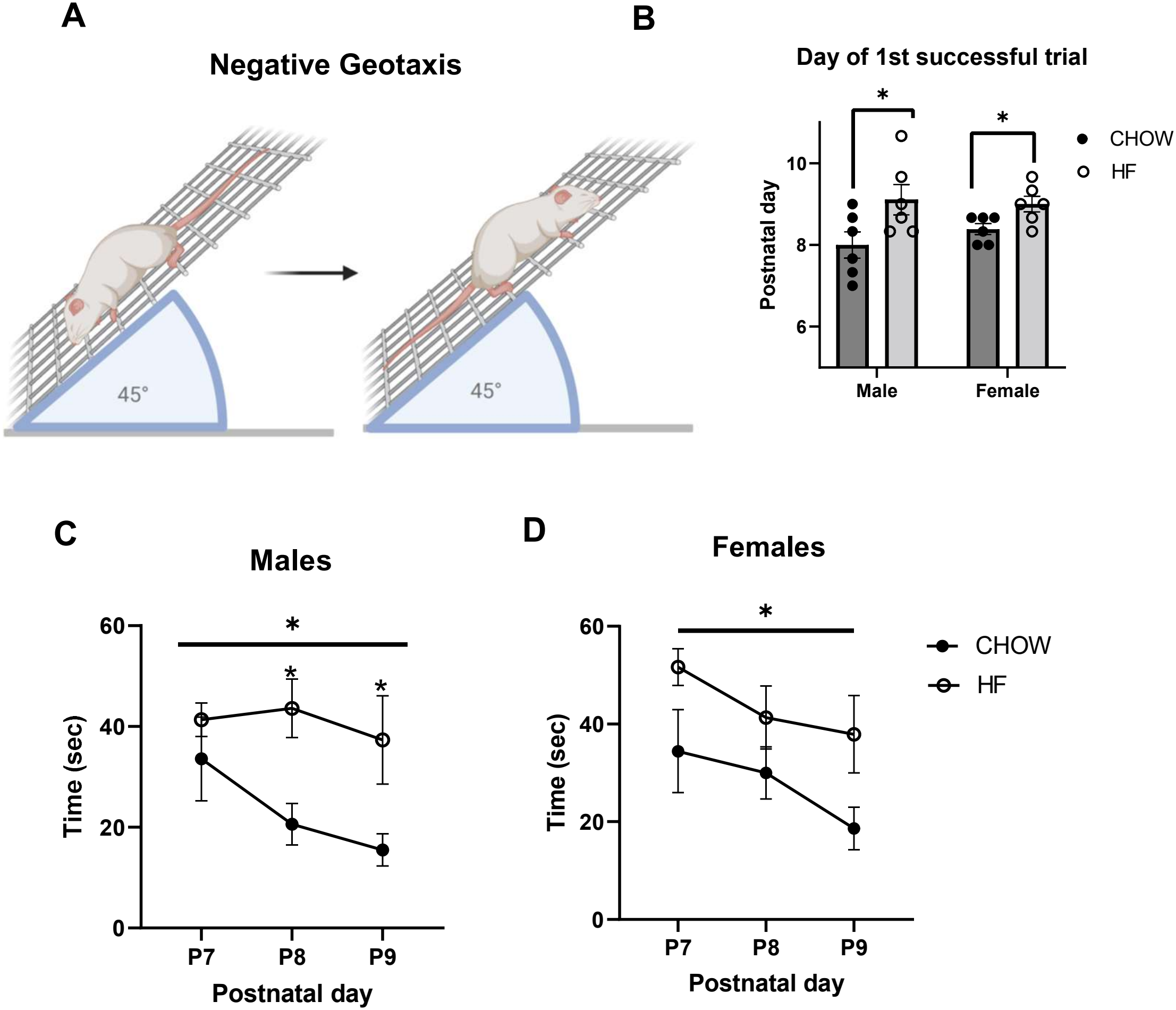
Negative Geotaxis. (A) Negative geotaxis diagram (Created in BioRender. Macias, L. (2026) https://BioRender.com/ma4oodd) (B) Both male and female HF offspring took longer to exhibit the behavior. Both (C) male and (D) female HF offspring took longer to perform the behavior compared to CHOW. (*p < 0.05)

While both male and female high fat offspring displayed developmental delay in the negative geotaxis test (Fig. 5a-d; p < 0.05), only females displayed delayed cliff avoidance (Fig. 6a; p < 0.05), while only males were delayed in surface righting time (Fig. 4c; p < 0.05) suggesting that there may be sex differences in the impact that maternal HF diet has on neurodevelopment. Delayed cliff avoidance seen in HF female offspring (Fig.6a) has also been reported in dopamine transporter knockout mice [23], and is thought be indicative of heightened impulsivity, a key feature in ADHD behavior. There was an overall effect of maternal diet on the acquisition of the air righting reflex at P14 with HF offspring being significantly delayed compared to controls (Fig. 6b; p<0.01). Interestingly, delayed air righting reflex has previously been reported in dopamine transporter knockout rat pups, a model used for studying ADHD [24].

**Figure 6.**
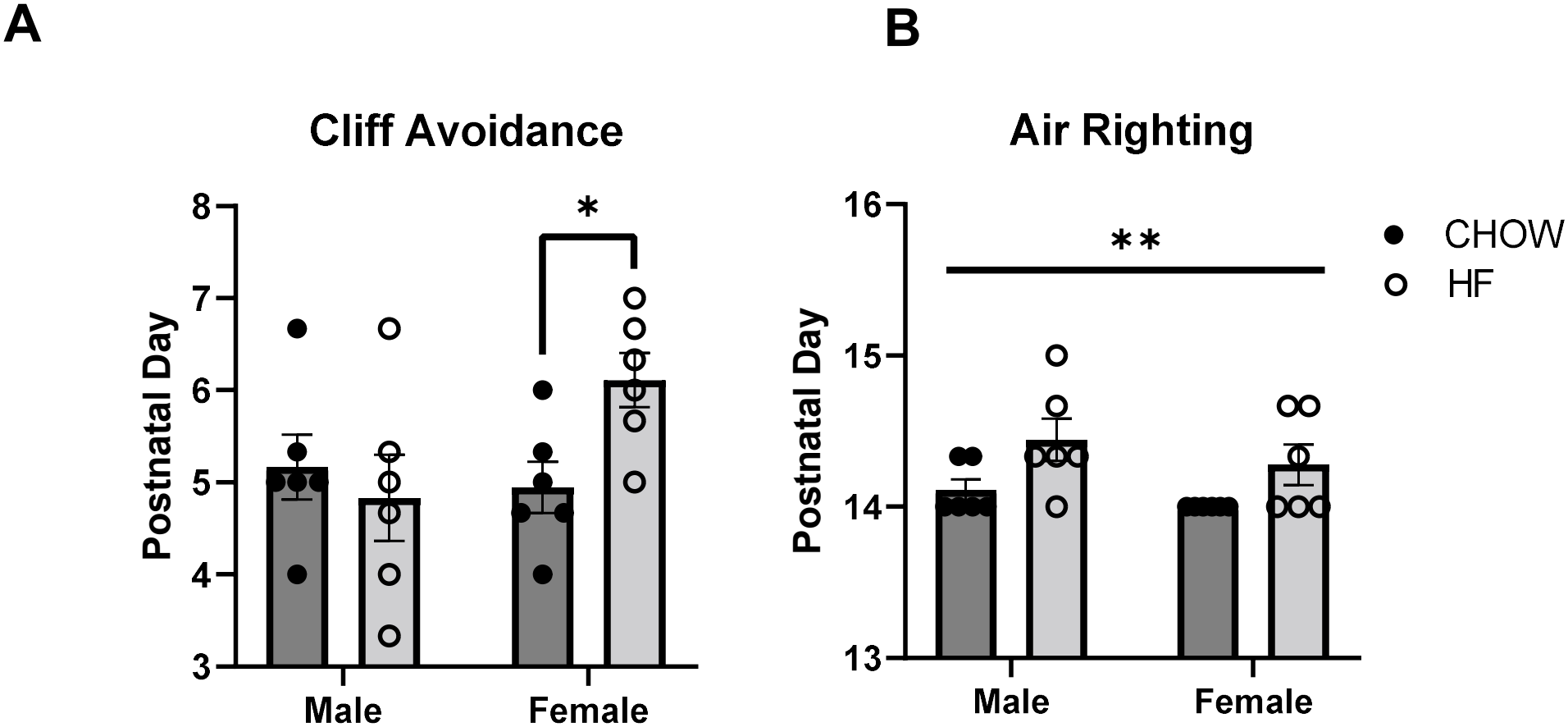
Cliff Avoidance and Air Righting. (A) Cliff avoidance was significantly delayed only in female HF offspring compared to CHOW. (B) Both male and female HF offspring were significantly delayed in the air righting task. (*p < 0.05 vs. HF female; **p < 0.01 vs. HF)

Based on the differences seen in behavior during the neonatal period, we hypothesized that inflammatory cytokines may be altered by P14 as there is bidirectional communication between the immune and nervous systems. We found that inflammatory cytokines IL-4 (p<0.01), IL-10 (p<0.01) and IFN-γ (p<0.05) were significantly increased in HF male plasma (Fig.7b, d, f), while CXCL1 was significantly decreased in HF males at P14 (Fig. 7g; p < 0.05). Although there was no effect of maternal diet on TNF-α levels, there was a substantial sex effect (p<0.01), with males having elevated levels compared to females (Fig. 7h).

**Figure 7.**
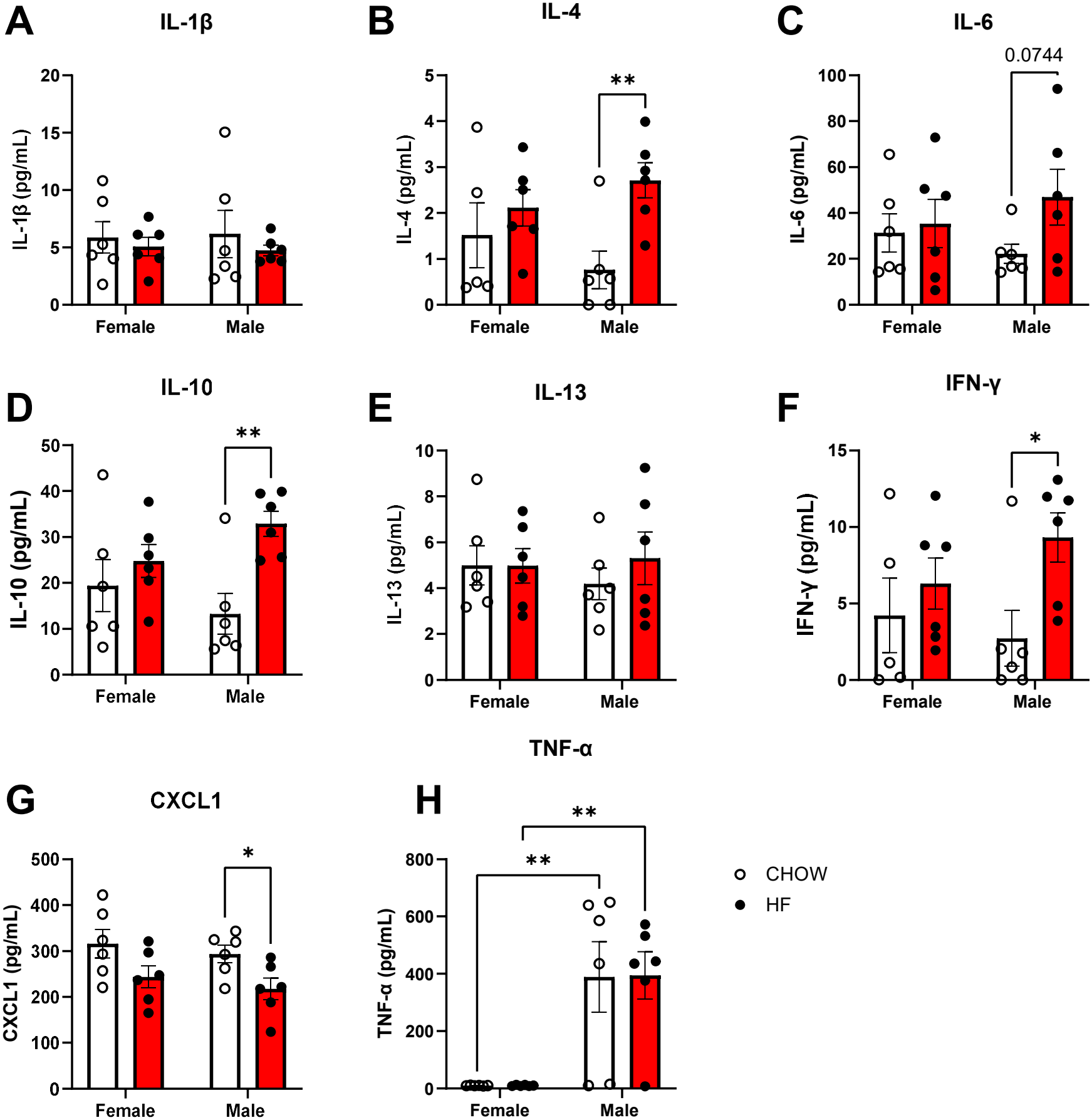
HF male offspring have altered levels of circulating inflammatory cytokines during neonatal development. Concentrations of inflammatory cytokines (A) IL-1β, (B) IL-4, (C) IL-6, (D) IL-10, (E) IL-13, (F) IFN-γ, (G) CXCL1, and (H) TNA-α, were measured in plasma collected from male and female rat offspring on postnatal day 14. Data are presented as mean ± SEM (n=6/group). *P<0.05, **P < 0.01 assessed by two-way ANOVA with multiple comparisons. ANOVA, analysis of variance; SEM, standard error of the mean.

## Discussion

It is well established that the intrauterine and early postnatal environment is critical for the proper development and growth of offspring [25]. The environment that offspring are exposed to during the perinatal period is strongly influenced by maternal diet. Intake of HF-diet during gestation has been well documented to alter offspring behavior in animal models; mHFD consumption is associated with increased anxiety-like behavior [26, 27], decreased sociability [28], impaired cognition [5, 27, 29], executive dysfunction [30], and altered reward-based behavior [31, 32] in offspring as well. Some proposed mechanisms for these outcomes in offspring include elevated systemic inflammation, excess nutrients, and perturbed hormone levels such as leptin that may negatively affect the perinatal environment that offspring are exposed to during development [33]. While leptin is necessary for the establishment of hypothalamic circuitry [34], exposure to a hyperleptinemic intrauterine environment results in abnormal development of neural projections containing AgRP [35] and increased number of orexigenic neurons [36] increasing risk for overeating and obesity in offspring. Our findings align with previous literature using mHFD models and extend these findings to altered behavioral and developmental outcomes during the neonatal period.

The most significant behavioral differences between maternal diet groups were seen in the negative geotaxis reflex between P7-9 with HF male and female offspring having increased latency to turn and face upwards toward the incline. Delayed attainment of negative geotaxis behavior has previously been associated with alterations in the development and function of the mesocortical dopaminergic system [37]. Song et al. reported altered reward behavior in HF offspring at weaning and in adulthood, which corresponded to elevated expression of dopamine and opioid-related genes in the central reward system [6]. These alterations may be attributable to deficits in reward system development that begins during the early neonatal period (P7-9) and may not be secondary to excess adiposity or weight gain. Visuospatial development is a confounding variable that can influence the result of the negative geotaxis test, as alterations in visuospatial processing have previously been noted in autism [38, 39]. Prior to eye opening, which occurs typically around P14, gravitational cues are the main driving factors for 180° rotation. The experiment was performed in the presence of light, which does not distinguish between gravitational and visual cues. However, there were no significant differences observed in the day of eye opening between maternal diet groups.

Other significant behavioral differences were sex-specific including delayed cliff avoidance in female HF offspring, associated with increased impulsivity [23], a key feature of ADHD, and increased latency for surface righting in male HF offspring indicative of delayed motor development [40, 41]. Cesarine et al., has previously demonstrated sex-specific behavioral outcomes in a mouse model of maternal high fat diet such as decreased sociability in females and decreased sucrose preference in males, although neonatal maternal separation induced ultrasonic vocalizations were decreased in both male and female HF offspring [42]. Male HF offspring had elevated toll-like receptor 4 (TLR4) signaling resulting in microglial phagocytosis of serotonin neurons in the dorsal raphe nucleus [42]. Endotoxin accumulation was also sex-specific with increased levels of lipopolysaccharide (LPS) in placentas of male HF offspring and in brain tissue of HF female offspring compared to controls.

There were several inflammatory cytokines that were altered in HF male plasma on P14. IL-4, which was significantly increased in HF males compared to controls in this study, is a type 2 cytokine with pleiotropic functions in adaptive immunity, allergy and cognition [43]. Elevated levels of circulating IL-4, often reported in those with early-life allergies or systemic infections, can disrupt microglial pruning during postnatal brain maturation [44, 45]. Peripheral injection of IL-4 in a mouse model of allergic asthma has previously been shown to diminish microglia-mediated pruning, permanently increasing cerebellar granule cells. These animals also showed hyperkinetic, impulsive behaviors reminiscent of ADHD and ASD [44, 45]. Another study using a rat model of mHFD has previously demonstrated increased hepatic *Il4* mRNA, IL-4 protein expression and immune cell infiltration in the liver of male offspring, but not female offspring. Interestingly, these alterations coincided with DNA hypomethylation and active chromatin marks in males, which may suggest that an epigenetic mechanism may play a role in sex-specific differences.

IL-10, which was significantly increased in HF male plasma on P14, functions largely as an anti-inflammatory cytokine by blocking pro-inflammatory signaling pathways [46]. Administration of IL-10 and/or IL-10 producing B cells has previously been shown to provide protection from maternal inflammation in a mouse model of infection using lipopolysaccharide (LPS) injection during pregnancy on G10 [47]. Although the maternal high fat diet model is not an acute stimulus like LPS injection, it’s possible that the HF male offspring may be mounting a compensatory immune response to LPS. HF-feeding is strongly associated with intestinal permeability and increased systemic levels of LPS [48–51]. Given that the milk fat content in the HF group has previously been shown to be significantly increased in our mHFD model [52], it is possible that HF offspring may have elevated LPS levels induced by increased fat intake either from milk, or direct consumption of mHFD. After eye opening occurs around day 14, pups often begin to seek out solid food to supplement milk intake, which may contribute to increased circulating LPS and subsequent immune response.

IFN-γ, a pro-inflammatory cytokine often studied in the context of prenatal infection [53, 54], was also elevated in HF males at P14. New evidence demonstrates that IFN-γ alters expression of genes linked to autism in addition to structural changes in a cerebral organoid model [54]. Interestingly, these alterations seemed to be regulated by the presence of microglia. Although these cytokines are crucial for immune protection, elevated levels in HF males at P14 suggests that there may be an inflammatory stimulus during this critical window of development. Of note, all mHFD-induced alterations measured in systemic inflammatory cytokines predominantly impacted HF males (Fig. 7). There is also a notable sex bias in the prevalence of neurodevelopmental disorders with diagnosis skewing towards boys compared to girls [55–58]. For example, a male to female ratio of 2:1 has been reported among individuals with intellectual disability/developmental delay [59, 60] and a 3:1 to 4:1 ratio for individuals with autism diagnoses [61, 62]. There are multiple factors that may contribute to this including X-chromosome vulnerability [63], increased mutational burden in females [64], increased resilience due to epigenetic modification in the female placenta [65], as well as diagnostic bias [66].

We have previously shown that HF offspring have altered gut microbiome composition as early as postnatal day 10 with increased fecal abundance of the microbes associated with inflammation and weight gain [67, 68], and decreased abundance of commensal microbes associated with metabolic health [69, 70]. Another contributing factor that shapes the infant gut microbiome is the mode of delivery. During a vaginal birth, offspring pass through the birth canal, first encountering microbes from the maternal vaginal canal and intestinal tract, which have been shown to provide beneficial commensal bacteria important for development [71]. Cesarian (C)-section delivery, which bypasses the birth canal, instead seeds microbes from maternal skin significantly imprinting on the developing gut microbiota composition resulting in several potential health consequences for offspring [72]. Similar to mHFD offspring, C-section is associated with overweight and neurodevelopmental deficits in children between 1-5 months with decreased scores in fine motor, gross motor, and language development compared to those born via vaginal delivery [73]. Recent data demonstrate that vaginal microbiota transfer to newborns partially restores C-section related microbiome disturbances [74–76], which may suggest that early microbial intervention could also benefit mHFD offspring. Together these data suggest that early microbial colonization is a crucial component of healthy offspring development.

In conclusion, maternal high fat diet consumption, has a profound effect on offspring developmental milestones, which may be driven by inflammatory mechanisms during the postnatal period rather than gestational period. This is parallel to what we have previously seen in microbiota composition, as offspring microbiota composition is largely determined by the postnatal maternal microbiome rather than the prenatal maternal microbiome. This may be driven by altered fat composition of milk from HF dams and/or other milk metabolites, which have yet to be measured. More research is necessary to determine exact mechanisms for delayed developmental milestones in HF offspring.

## Statements

## Acknowledgments

Authors would like to thank Riddhi Patel for her technical assistance with the inflammation studies.

## Statement of Ethics

All animal procedures were approved by the Animal Care and Use Committee of the Johns Hopkins University School of Medicine; approval number: RA21M171.

## Author Contributions

LKM: Conceptualization, Data curation, Data collection (Behavioral testing), Animal handling, Formal analysis, Funding acquisition, Investigation, Methodology, Writing-original draft, Writing-review & editing.

LDS: Data collection (MSD plate), data analysis (inflammatory cytokines), sample collection

ZAC: data interpretation, writing-review & editing

SO: body weight, animal handling

SAA body weight, animal handling

LLJ: Resources (provided access to Mesoscale Discovery Platform), Methodology (provided protocols for inflammatory cytokine quantification)

THM: Methodology, Writing-review & editing

KLT: Conceptualization, Methodology, Writing-review & editing, Funding Acquisition, Supervision, Resources

